# Human brain organoids display sleep-like slow-wave activity modulated by cholinergic stimulation

**DOI:** 10.64898/2026.12.09.772604

**Authors:** Sonia Cerchio, Federico Tozzi, Flavio Fontana, Gemma G. Giro, Jens C. Schwamborn, Chiara Magliaro

## Abstract

Studying the network dynamics of human sleep and wake requires a model that retains the cellular and regional heterogeneity of the human brain. Whether such dynamics can be elicited and controlled in a human *in vitro* model remains unexplored. Here, we show that human whole-brain organoids spontaneously exhibit a Delta-dominated, sleep-like default state, and that acute cholinergic stimulation with Carbachol shifts network state toward a hyperactive, wake-like regime, with a transition between discrete Delta states detected in a subset of recording sites. Repeated weekly administration over six weeks was compatible with the functional maturation of the networks, supporting the feasibility of longitudinal studies. Together, these findings provide a methodological and experimental framework for studying sleep-wake and wake-like network stares in human whole-brain organoids, with potential applications in the physiopathology of sleep disorders.

## Introduction

Sleep is an ubiquitous biological process, essential for cognitive function, metabolic homeostasis, and synaptic plasticity [1, 2]. In the last century, the study of the electrophysiological features of sleep and wake in humans has been performed almost exclusively relying on scalp electroencephalogram (EEG). These recordings revealed that, from an electrophysiological point of view, while non-rapid-eye-movement (NREM) sleep is dominated by high-amplitude, low-frequency slow waves, wakefulness is defined by low-amplitude, high-frequency desynchronized activity [3]. At the cellular and network levels, such macroscopic signatures lead to typical dynamics: during sleep, cortical neurons alternate between UP periods, in which they fire much as they do during waking, and hyperpolarized DOWN periods with poor activity, by contrast during waking firing is tonic and irregular [3, 4]. The UP/DOWN alternation in sleep is an emergent property of the cortical networks – since it was spontaneously observed in isolated cortical slices – arising through the interplay of recurrent excitation, inhibition, and activity-dependent adaptation currents [5]. In this scenario, sleep and wake can be considered as network states.

Due to its spatial resolution and the presence of filtering barriers – *i.e.* dura mater, skull, and scalp – classical EEG can faithfully report only dynamics occurring across large cortical areas, that in turn can describe sleep and wake only as brain-wide and mutually exclusive states. This perspective was overturned by more recent evidence, suggesting that sleep is a local phenomenon. In 2004, Huber and co-workers observed that slow waves can be induced regionally by prior local activity [6], while four years later sleep has been proposed as a property of individual neuronal assemblies rather than of the whole brain [7]. Finally, Vyazovskiy and coworkers demonstrated how cortical neurons in behaving, awake rats can exhibit DOWN periods in one cortical area while neighbouring areas remain awake [4].

*In vitro* cultures can offer a tractable model that can help to elucidate the mechanistic core of sleep and wake at a finer scale, *i.e.*, resolved electrode-by-electrode across sub-millimetre distances. When derived from pluripotent stem cells, these models additionally preserve donor-specific genotypic and phenotypic features, offering a personalized perspective into the physio-pathological mechanisms of sleep.

To date, few *in vitro* models have attempted to reproduce sleep-wake electrophysiological correlates. The first attempts in this direction showed that animal-derived neuronal monolayer assemblies cultured on MEAs present synchronized, low-frequency firing patterns similar to *in vivo* slow-wave oscillations, a key hallmark of the sleep-like state [8]. Also, human cortical organoids spontaneously develop a nested and periodic oscillatory network activity, depending on glutamatergic and GABAergic signalling [9]. It has been already observed that seven-month-old organoids recapitulate features of the preterm neonatal EEG, in particular showing the alternation between synchronized population events and quiescent intervals that defines the cortical slow oscillation *in vivo*. These findings suggest that organoids can generate network-level dynamics that are electrophysiologically interpretable in the same terms used for human recordings – a property that monolayer neural networks have only partially demonstrated [9] – and support the view that sleep-like dynamics may be an intrinsic property of any viable neuronal network. Supporting this, the absence of a subcortical arousal system *in vitro* (namely, thalamus, basal forebrain, brainstem neuromodulatory nuclei), would explain the emergence of only one brain state [10].

In this scenario, and in the perspective of exploiting *in vitro* models to study sleep-to-wake dynamics, the need for an external modulation of the electrophysiological behaviour of the networks arises. In this direction, the administration of neuromodulators has been explored [11]. Among them, cholinergic tone is a principal determinant of cortical state, and the muscarinic/nicotinic agonist Carbachol acts directly on cortical tissue to reduce the adaptation and potassium conductance that determines UP states [12]. Even if in this network model it is observable a shift from bistable slow oscillations toward a more sustained, tonic, higher-frequency firing [8], *in vitro* neural networks in monolayers present some limitations. As an example, unlike in cortical slices and intact brains, the Perturbational Complexity Index (PCI) in cortical cultures displayed only a moderate increase after perturbation [8]. This likely reflects the reduced cytoarchitectural complexity and cell-type diversity of 2D dissociated cultures.

Shifting the focus to three-dimensional (3D) assemblies, a first attempt to revert the baseline electrophysiological sleep-like state of a human cortical organoid was reported by Trujillo et al [9]. In this study it was observed that 10 μM bicuculline – a competitive GABA-A receptor antagonist – can strongly attenuate the DOWN state, resulting in a sustained firing pattern. However, this approach on cortical organoids excludes the interaction between cortical and subcortical regions of the brain, which, even if not subject to the spontaneous sleep-to-wake cycling as *in vivo*, may strongly impact on sleep-to-wake dynamics also *in vitro*. Even though this interaction may be replicated, instead, in Whole-Brain organoids (hWBOs) [13], this technology has, to date, been never used to model reversible physiological states such as sleep and wakefulness. Thus, in this work, we validate hWBOs as a suitable model for studying sleep *in vitro*. We exploit HD-MEAs technology to characterize its electrophysiological baseline condition, identifying a natural sleep-like state, and we simulate the electrophysiological transition to a Carbachol-induced, wake-like state. Finally, we show that repeated Carbachol administrations can be sustained over 6 weeks without compromising network function, paving the way for longitudinal studies of brain-state dynamics *in vitro*.

## Results

### hWBOs contain cortical and cholinergic populations and spontaneously exhibit a sleep-like oscillatory state

We used human Whole-Brain organoids (hWBOs), which recapitulate a broad diversity of the cell types and a complex cellular organization [14], derived from two different healthy cell lines (WT15 and WT232). Because cortical neurons are the primary drivers of slow-wave oscillations and overall sleep dynamics *in vivo* [15], and astrocytes modulate neuronal excitability, synaptic transmission and sleep-wake homeostasis [16, 17], we first assessed whether both cell populations were present.

The hWBOs from both cell lines expressed different markers: MAP2 – identifying mature neurons, – SATB2 – identifying upper layer cortical neurons, – and CTIP2 – identifying deep-layer cortical neurons – (Figure 1.a). S100B-positive astrocytes were also detected in both lines (Figure 1.b). Furthermore, choline acetyltransferase (ChAT)-positive cells (Figure 1.c) indicate the presence of neurons capable of synthesizing acetylcholine. Because Carbachol, the cholinergic agonist used in this study to induce a transition from the sleep-like to a wake-like network state, acts on both muscarinic and nicotinic receptors, this finding supports the presence of an endogenous cholinergic system that can be engaged with a Carbachol-mediated pharmacological modulation.

**Figure 1.**
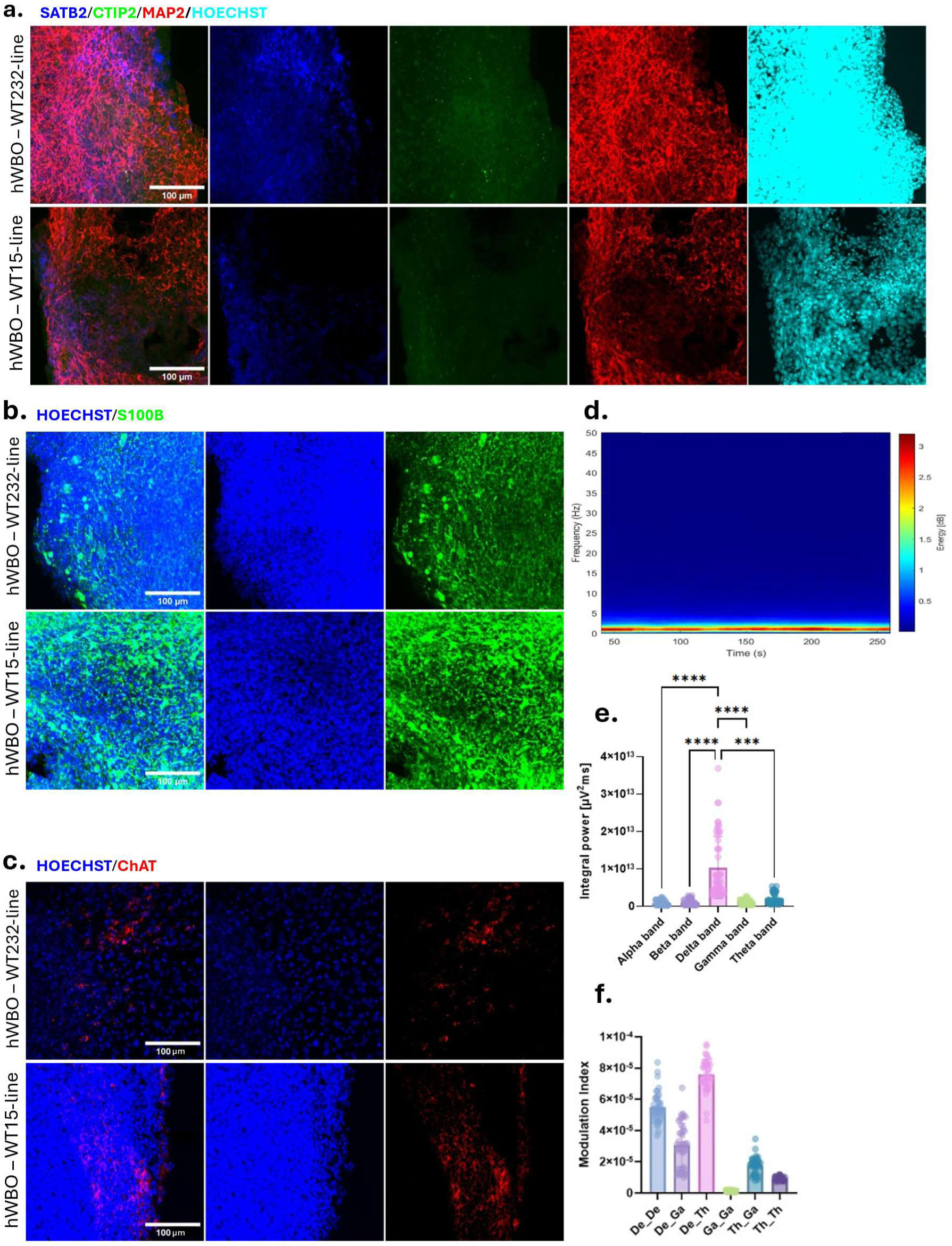
hWBOs contain cortical, astrocytic and cholinergic populations and exhibit a sleep-like electrophysiological profile. **a.** Representative confocal images of a 70-µm hWBOs section from WT232 and WT15 cell lines, immunostained with cortical markers SATB2, CTIP2 and MAP2. Hoechst staining is not included in the merged image to avoid excessive colours overlapping. **b.** Representative confocal images of a 70-µm hWBOs section from WT232 and WT15 cell lines, immunostained with astrocytic marker S100B and Hoechst. **c.** Representative confocal images of a 70-µm hWBOs section from WT232 and WT15 cell lines, immunostained with cholinergic network marker ChAT and Hoechst. Scale bars for (a) to (c): 100 µm **d.** Representative multitaper spectrogram (0.5-50 Hz) of the LFP signal recorded from one hWBO. **e.** Integral Power of the five frequency bands representative of network behaviour, extracted from the LFP signal generated by the hWBOs. **f.** Modulation Index (MI) of the different combinations of waves, quantifying phase-amplitude coupling for each band pair, extracted from the LFP signal generated by hWBOs derived from the two cell lines (WT232 and WT15). Significant comparisons shown in supplementary S1. For (e) and (f), each dot represents the value of the parameter for an organoid derived from either the WT232 or WT15 cell line (value averaged across all the spots of that organoid). After outlier identification, Friedman test followed by Dunn’s multiple comparison test was performed, on organoids derived from one of the three independent batches per cell line (n = 24 organoids in total), ∗p ≤ 0.05, ∗∗p ≤ 0.01, ∗∗∗p ≤ 0.001, and ∗∗∗∗p ≤ 0.0001.

To characterize the spontaneous oscillatory activity, we extracted the local field potential (LFP) from the HD-MEA recordings, and computed multitaper spectrograms over the 0.5–50 Hz range [18]. This range covers the Delta, Theta, Alpha and Beta bands entirely, and only the lower portion (30–50 Hz) of the Gamma band, which is defined here as 30–300 Hz (see Methods). Because LFPs reflect the integrated activity of local neuronal populations [19], signals were averaged across neighbouring active electrodes (spots), before analysis. Multitaper analysis showed that the LFP spectral power in hWBOs was largely confined within the Delta band (Figure 1.d). Consistently, band-limited Integral Power, computed independently from the Wavelet-reconstructed signals, was significantly higher in the Delta than in other higher-frequency bands (Figure 1.e, Friedman test followed by Dunn’s post-hoc test, *p*-value ≤ 0.001 and *p*-value ≤ 0.0001 for the individual comparison).

To explore cross-frequency interactions, we quantified phase-amplitude coupling via the Modulation Index (MI) [20] for all band pairs Figure 1.f in particular shows the analysis on Delta, Theta and Gamma band pairs, as Delta–Gamma and Theta–Gamma coupling are the most widely characterised cross-frequency interactions associated with sleep and wake states [20]; moreover, Alpha and Beta bands marginally contributed to the overall LFP power in our recordings. Among the band pairs considered, the highest MI values were observed for Delta phase, suggesting that at, the baseline, Delta oscillations preferentially modulate the amplitude of faster rhythms. Together, the predominance of Delta-frequency power and Delta-centered phase-amplitude coupling indicates that unstimulated hWBOs spontaneously exhibit an oscillatory regime resembling that of slow-wave sleep-like state.

### Carbachol increases spiking and network bursting in hWBOs

Acute application of 20 μM Carbachol (CCH) altered both multi-unit activity (MUA) and local-field potential (LFP) features in hWBOs.

Starting with the MUA analysis, we observed the increase of the mean firing activity after CCH administration, as shown in the spatial map of the electrode for a representative organoid, automatically generated from the MaxLab software, in Figure 2.a. Then, MUA metrics were computed for each electrode, without averaging across spots. CCH increased both mean firing rate MFR and the mean burst rate MBR (Figures 2.c and e, Wilcoxon test, *p*-value ≤ 0.05 and *p*-value ≤ 0.001), indicating an enhanced activity and greater temporal clustering of spikes. Accordingly, the inter-spike interval ISI and inter-burst interval IBI decreased, although only the latter reached statistical significance (Figure 2.d and Figure 2.f, Wilcoxon test, *p*-value > 0.05 and *p*-value ≤ 0.01). At the network level, CCH increased the number of network bursts (per 300 s recording) and shortened the inter-network burst interval (Figure 2.g and Figure 2.h, Wilcoxon test, *p*-value ≤ 0.001 and *p*-value ≤ 0.0001). Together, these data suggest that CCH increased neuronal activity both locally, *i.e.* at individual electrodes, and across the network, as reflected by more frequent network bursts.

**Figure 2.**
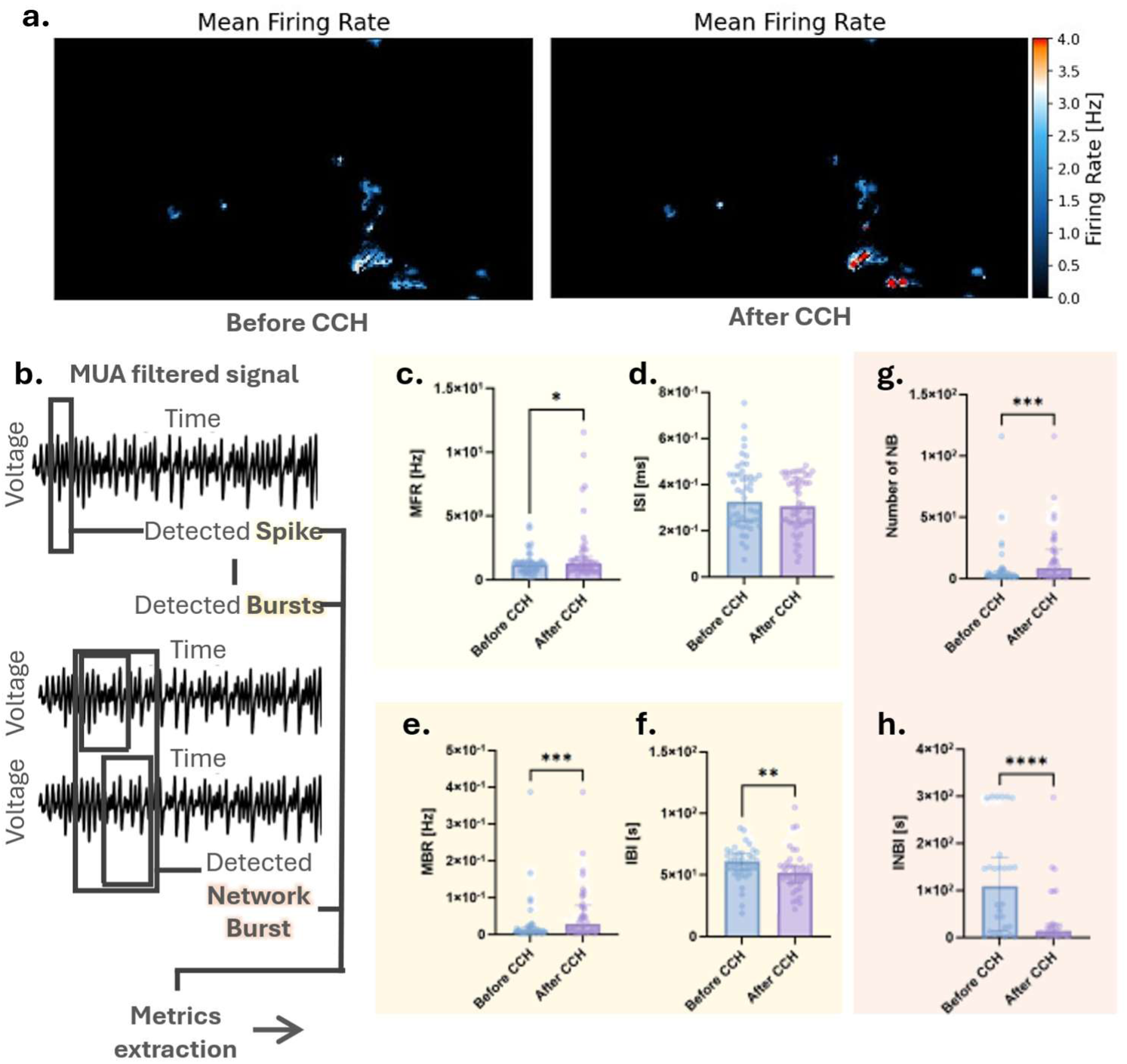
hWBOs shift to a hyperactive state after exposure to Carbachol. **a.** Representative spatial maps of the Mean Firing Rate (Hz, colour-coded) across the HD-MEA electrodes for one hWBO, before (left) and after (right) CCH exposure. Maps were generated with the MaxLab Live software and are shown for qualitative illustration only. **b.** Schematic representation of MUA-metrics extraction. **c.** Mean Firing Rate (MFR). **d.** Inter-Spike-Interval (ISI). **e.** Mean Burst Rate (MBR). **f.** Inter-Burst-Interval (IBI). **g.** Number of Network Bursts. **h.** Inter-Network-Burst-Interval (INBI). For (c) to (f), each point represents the mean of the parameter value over all the electrodes collecting signal from the same organoid. For (g), each point represents the number of network bursts (NB) detected in one organoid during the recording; for (h), the mean INBI of that organoid. All organoids were generated from either WT232 or WT15 cell lines, with the genotype not impacting on the metrics reported (see supplementary S3). After outlier identification, Wilcoxon matched-pairs signed-rank test, between the parameter values evaluated in the before CCH and after CCH exposure (n = 50 organoids in total), ∗p ≤ 0.05, ∗∗p ≤ 0.01, ∗∗∗p ≤ 0.001, and ∗∗∗∗p ≤ 0.0001. Data are shown as median ± interquartile range.

### Carbachol reduces slow-wave LFP power and induces state transitions in a subset of hWBO regions

At the LFP level, CCH reduced slow oscillation activity, most prominent in the Delta band.

More specifically, both mean Delta spectral power (Figure 3.c, Wilcoxon test, *p*-value ≤ 0.05) and the Delta integral power (Figure 3.d, Wilcoxon test, *p*-value ≤ 0.05) decreased after CCH exposure. Theta integral power, the second most prominent rhythm in hWBOs, also decreased (Figure 3.e, Wilcoxon test, *p*-value ≤ 0.01). As Delta oscillations are a hallmark of slow-wave sleep *in vivo* [15, 21], this reduction is consistent with a CCH-induced shift away from the sleep-like state. These reductions, consistent across organoids (median decrease of 9% and 11% for Delta and Theta integral power, respectively), prompted us to investigate whether the effect was driven by specific regions.

**Figure 3.**
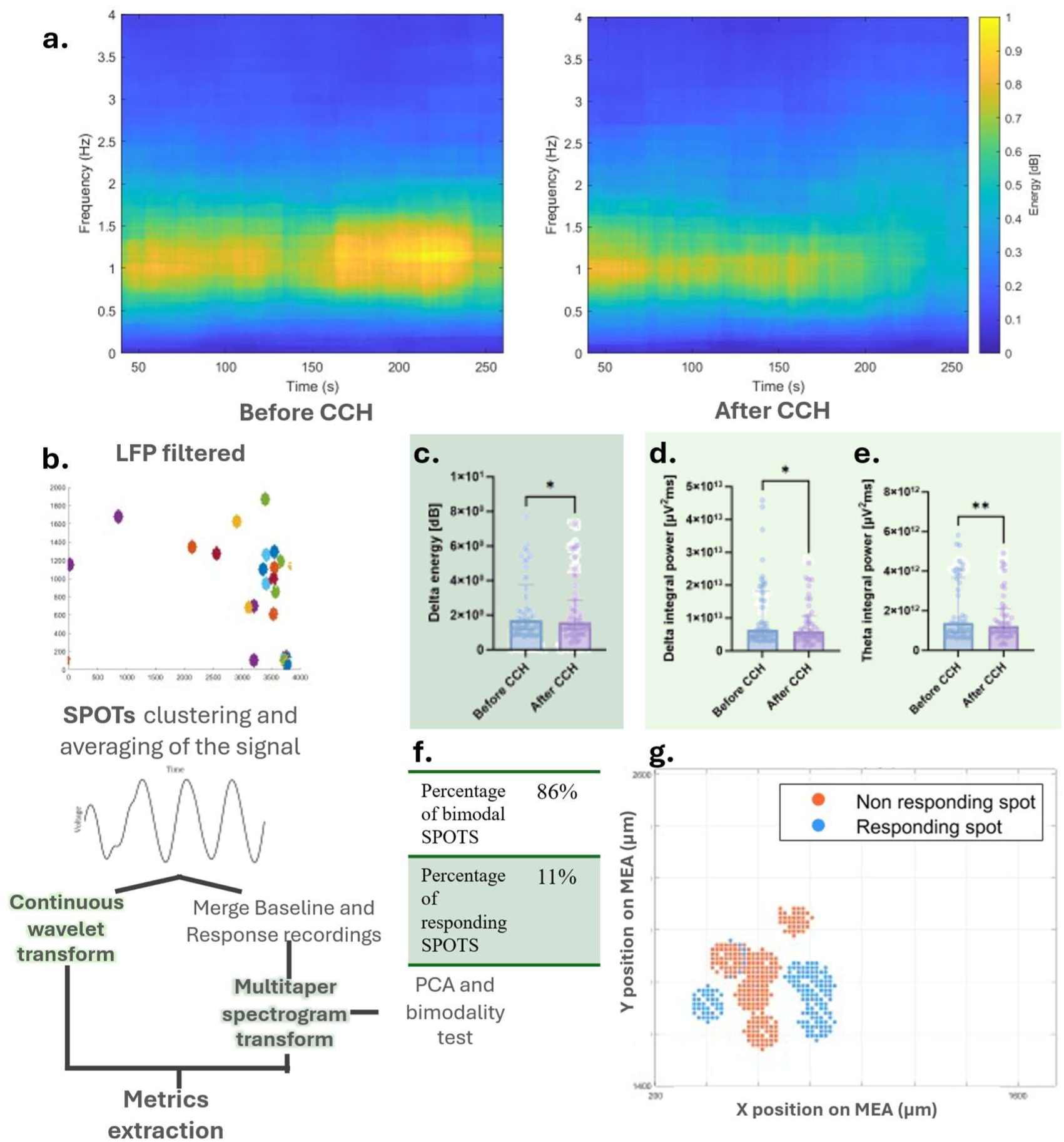
hWBOs exhibit localized LFP response to CCH exposure. **a.** Multitaper spectrograms showing the effect of neuromodulator stimulation on one construct Delta Band Energy (0-4Hz). The images are representing the electrophysiological condition of a hWBO before and after CCH exposure. **b.** Schematic representation of the LFP-metrics extraction. **c.** Delta spectral power [dB]. **d.** Delta Integral Power [μV²·ms]. **e.** Theta Integral Power [μV²·ms]. **f.** Percentage of bimodal SPOTs and Responding SPOTs following CCH exposure. **g.** Exemplary spatial distribution of responding and non-responding spots of a hWBO. The organoid shown was selected to illustrate the spatial distribution of CCH-responding spots and displays a higher proportion of responders than the overall population (11%). For all the metrics from (c) to (e), each point represents the mean of the parameter value over all the SPOTs collecting signal from the same organoid. All organoids were generated from either the WT232 or WT15 cell lines, with the genotype not impacting on the metrics reported (see supplementary S3). After outlier identification, Wilcoxon matched-pairs signed-rank test, between the parameter values evaluated in the before CCH and after CCH exposure (n = 50 organoids in total), ∗p ≤ 0.05, ∗∗p ≤ 0.01, ∗∗∗p ≤ 0.001, and ∗∗∗∗p ≤ 0.0001. Data are shown as median ± interquartile range.

To test whether these changes reflected a transition between discrete network states, we concatenated the recordings before CCH and the after CCH exposure and applied the Principal Component Analysis (PCA) to the spot-level concatenated multitaper spectrogram. We tested the distribution of the PC1 for bimodality (Hartigan’s Dip test, see Methods). Although 86% of spots showed a bimodal PC1 distribution, only 11% of all spots (95/829 spots on 38 organoids) met both the first and the second criterion, *i.e.,* showed a transition from a high-Delta to a low-Delta state after CCH exposure (Figure 3.f). Thus, CCH induced a clear state transition in a restricted subset of spots, and the response was spatially heterogeneous within and across the organoids. This is in line with the heterogeneous cellular composition of the construct and the presence of CCH-responsive cortical regions whose spatial extent and distribution may vary across organoids.

Because sleep can occur locally, with cortical regions locally expressing different vigilance states [2, 4], we examined the spatial distribution of responding and, in turn, non-responding spots. Within the same organoid, the responding spots were located adjacent to the non-responding ones, as observed in Figure 3.g. Responding and non-responding spots coexisted in 31% of the organoids analysed. This spatial heterogeneity might be reminiscent of the local, region-specific state dynamics described *in vivo*.

### hWBO networks continue to mature under repeated Carbachol exposure

CCH is widely used *in vitro* to induce network oscillations [22]. However, the effects of repeated CCH exposure on neuronal circuits over extended periods, specifically over several weeks, have, to our knowledge, never been characterized.

Since modelling recurrent state alternations would require repeated stimulation, we exposed hWBOs to weekly CCH stimulation for six weeks. In two representative organoids shown, electrode activity maps extracted from the MaxLab software exhibit a progressive expansion in the active areas and in the firing rate from week 1 to week 6 (Figure 4.a). Consistently, baseline MUA metrics increased over time: Mean Firing Rate (MFR), Mean Burst Rate (MBR), and Number of NB (Figure 4.c, e, f). The Number of active electrodes increased for up to week 5 and decreased at week 6 (Figure 4.d). Thus, hWBOs were functionally active and their networks continued to mature despite repeated CCH exposure, following a developmental trajectory comparable to that reported for untreated human organoids [9].

**Figure 4.**
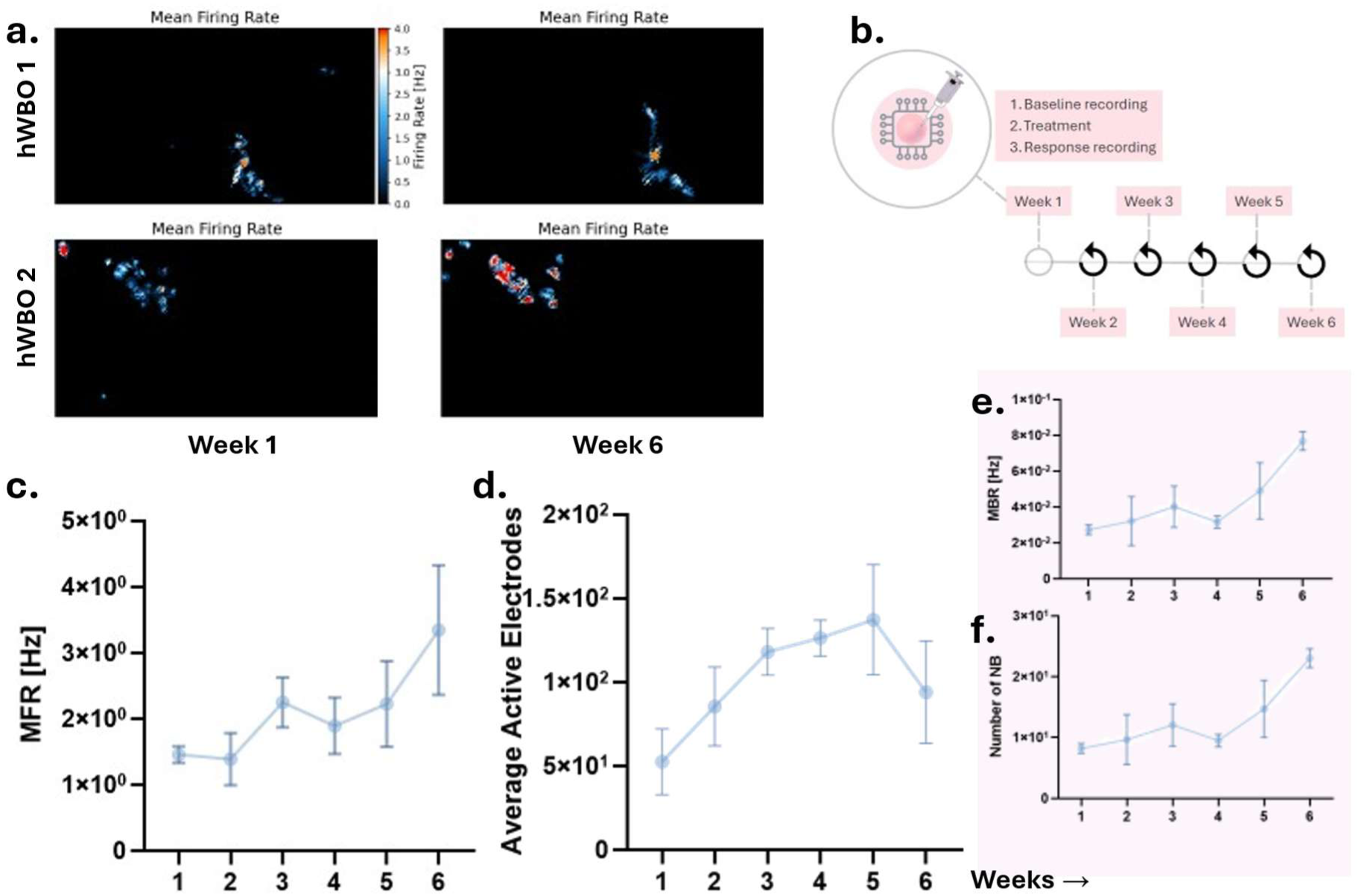
hWBO networks continue to mature over six weeks of repeated CCH exposure. **a.** Representative spatial maps of the Mean Firing Rate (Hz, colour-coded) across the HD-MEA electrodes for two hWBOs at week 1 and week 6 of CCH repeated exposure, before CCH exposure (*i.e*., baseline). Maps were generated with the MaxLab Live software and are shown for qualitative illustration only. **b.** Schematic representation of the CCH repeated administration pipeline. **c.** Mean Firing Rate (MFR). **d.** Number of Active Electrodes. **e.** Mean Burst Rate (MBR). **f.** Number of NB. For (c) and (e), each point represents the mean of the parameter value over all the electrodes collecting signal from the same organoid, averaged across organoids. For (d) and (f), each point represents a unique value for each organoid, averaged across organoids. All organoids (n = 50 organoids in total) were generated from either WT232 or WT15 cell lines, with the genotype not impacting on the metrics reported, see supplementary S3. Data are shown as median ± interquartile range.

## Discussion

Sleep and wake are associated with distinct network states, whose alternation *in vivo* is governed by neuromodulatory systems, among which the cholinergic one plays a pivotal role [23]. *In vitro* sleep research is currently facing two limitations: i) translating information collected to describe an intact, embodied brain into an isolated, sensory-deprived neuronal network is not trivial, and ii) to date, few *in vitro* models have attempted to reproduce sleep-to-wake electrophysiological states and to exhaustively characterise them, and rarely those models were human-derived.

Nevertheless, human neural organoids can adapt their network activity in response to external stimuli [24], suggesting that their networks can be probed using drugs. Moreover, it is documented the presence of cortical and subcortical identities within whole-brain [13, 14]. These findings corroborate the idea that human brain organoids might represent a tractable model for characterising sleep-like and wake-like network states *in vitro*.

In this study we provide a proof of concept of this approach. More in detail, we show that whole-brain organoids derived from two healthy donors contain cortical neuronal population, glial cells and cholinergic neurons, *i.e.,* the cellular substrate required for cholinergic modulation of the cortical activity. We further identify an electrophysiological baseline dominated by Delta-frequency activity and Delta-centred phase-amplitude coupling, consistent with a sleep-like state. This is in line with a previous work in human-derived models, where prominent oscillatory power in the Delta range and synchronous network events were identified in organoids [9], and supports the view that sleep-like dynamics may be an intrinsic property of viable neuronal networks – an assumption in line with previous work on cortical monolayers [8].

Due to the absence of the subcortical systems that in vivo orchestrate state alternation, in whole-brain organoids, we designed an experimental pipeline to induce a transition away from the sleep-like default state. Detection of such transitions relied on characterising the network activity with a combination of multi-unit activity, which describes the high-frequency dynamics, and local field potentials, which describe the low-frequency ones. Even if linked to different frequency ranges, the two signals are not independent: indeed, specific spiking patterns contribute to the local field potential, which in turn partly reflects the underlying population activity [19]. When stimulated with Carbachol, human whole-brain organoids shifted to a hyperactive state, both at level of individual electrode, as reflected by the increase in the Mean Firing Rate, and at the network level, as indicated by an increase in the number of Network Bursts. This is in line with the increased firing rates observed in awake compared with anesthetized animals [3], and with the effect of Carbachol at the cellular level, which is known to increase neuronal excitability by reducing adaptation currents [12]. However, inhibitory microcircuits are reported to be still immature at this developmental stage [9]; thus, the response we observe cannot be described as a transition to tonic, desynchronised firing, and it is more appropriately interpreted as an intense, localized hyperactivation, *i.e.,* a wake-like state rather than genuine wakefulness.

At the level of low-frequency dynamics, Carbachol reduced power in the Delta and the Theta band, consistent with a shift away from the sleep-like state [15, 21, 25]. In a subset of spots, the Principal Component analysis identified discrete functional states, and a transition between them following drug administration. Notably, this response is spatially heterogeneous and affects only specific subsets of organoid subregions. This spatial restriction might be consistent with what is known about slow waves in the human brain. Indeed, Nir and colleagues reported that slow waves are predominantly local events, involving on average 27.1% ± 0.4% of the monitored brain regions, with 85% of them detected in fewer than half of the recording sites [26]. The percentage reported in our paper is not directly comparable to this previous work, since it quantifies the spatial extent of individual slow waves rather than the fraction of sites undergoing a pharmacologically induced transition. However, they both point to the same principle, namely that cortical state is expressed at a local scale. If confirmed, this would suggest that the same self-organising principle operates across scales, and that state heterogeneity can emerge from cortical network dynamics alone. Finally, the same constructs tolerated weekly Carbachol administration over six weeks, with baseline activity continuing to increase across weeks, indicating that repeated stimulation is compatible with ongoing functional maturation and that longitudinal designs are feasible.

The recording protocol was purposely designed to minimise any non-pharmacological changes in the network states. As such, the Baseline activity was recorded right before Carbachol administration, so that time-dependent changes in network activity are unlikely to account. Moreover, to minimise any mechanical or thermal perturbations which might alter the network activity, the Response recording started 6.5 minutes after administration, and the MaxTwo system includes active temperature, humidity and CO₂ control.

The work presented here is intended as a proof of concept, thus some limitations should be noted. Indeed, receptor specificity in whole-brain organoids was not established, *e.g.,* using muscarinic or nicotinic antagonists such as atropine or mecamylamine, the effects obtained cannot therefore be uniquely attributed to cholinergic receptor activation. Moreover, a reduction in Delta power is not a cholinergic-specific effect [27]. A non-cholinergic excitatory control, such as a glutamatergic agonist producing a comparable increase in spiking activity, would therefore be required to attribute the effect to cholinergic receptor activation. Finally, further developments can be focused on the reversibility of the protocol, to robustly demonstrate the return of the network to its baseline.

In conclusion, this work provides a methodological and experimental framework for studying sleep-like and wake-like network states in human whole-brain organoids. These constructs contain the cellular substrate of cortical and cholinergic circuits, display a spontaneous, Delta-dominated electrophysiological state and respond to cholinergic stimulation with a hyperactive, wake-like regime that in a subset of regions takes the form of a discrete state transition. Repeated administration over six weeks is compatible with network maturation: this represents a necessary precondition for protocols in which state switching is repeatedly applied over time. Future work should establish receptor specificity with cholinergic antagonists, test the reversibility of the transition, explore additional neuromodulatory compounds and evaluate the contribution of electrical stimulation.

Because whole-brain organoids can be derived from any individual, the protocol described in this work can be applied to patient-derived lines, to examine how sleep disorders of genetic origin are reflected in network activity. Moreover, since the same constructs can be followed for weeks, altered sleep-like dynamics could be tracked over time. Finally, the possibility of pharmacologically shifting a human network between sleep-like and wake-like regimes in a controlled setting provides a tractable platform for testing new compounds acting on sleep architecture.

## Methods

### Cell lines maintenance and whole-brain organoids generation

For the organoid generation, two human induced pluripotent stem cell (hiPSC) lines coming from healthy donors were used: WT15-line from ALSTEM and WT232-line [28]. Both lines were routinely tested for mycoplasma and characterized for karyotype and pluripotency markers. Cells were maintained in Stemflex medium (Gibco, cat. no. 3011387, added with Stemflex supplement cat. no. 3011407 and Penicillin-Streptomycin 1% V/V, cat. no. 15140-122) in 6-Well plates coated with Geltrex (ThermoFisher, cat. no. A1413302), previously diluted 1:100 in Knock-out DMEM (Gibco, cat. no. 10829). Depending on confluency, passaging was performed every 3-4 days, using Accutase (Stemcell technologies, cat. no. 07922) as dissociation agent, diluted with Stemflex before centrifugation at 300xg for 3 min. Cells were then plated onto freshly Geltrex-coated plates. After passaging, hiPSCs were cultured in Stemflex complete medium with 10 μM ROCK inhibitor Y-27632 (Adooq Bioscience, cat. no. A11001) for 24 h after seeding. All cells were cultured at 37°C with 5% CO_2_ and 95% humidity.

Human whole-brain organoids (hWBOs) were generated adapting protocols available in the literature [13], skipping the Geltrex embedding step. Briefly, hiPSCs were dissociated in single cells and then allowed to re-aggregate in EBs, seeding them in 96-Well round bottom ultra-low attachment plates (9000 cells per well), and keeping them in hiPSCs medium (Stemflex medium with 10 μM ROCK inhibitor Y-27632 and bFGF 4 ng/μl – PeproTech, cat. no. 100-18B) for 5 days. From day 6 to day 11 EBs were maintained in Neural Induction medium (DMEM F12 medium – Gibco cat. no. 21331 – with GlutaMAX 1% V/V – Gibco, cat. no. 35050 –, Penicillin/Streptomycin 1% V/V, Non-essential aminoacids 1% V/V – Gibco, cat. no. 11140 –, N2 1x – Gibco, cat. no. 17502 –, Heparin 1 μg/ml in milliQ water – Stemcell technologies, cat. no. 07980), to induce neuroectodermal differentiation. Three independent batches (*i.e.,* independent differentiation started from distinct hiPSC passages) were generated for each cell line. Then, from day 12 to day 16 they were cultured in Cerebral organoid Differentiation Medium without Vitamin A (DMEM F12 medium and Neurobasal medium – Gibco, cat. no. 21103 – 1:1 with GlutaMAX 1% V/V, Penicillin/Streptomycin 1% V/V, Non-essential aminoacids 1% V/V, N2 1x, B27 without Vitamin A 1x – Gibco, cat. no. 12587 –, Insulin 6.2 ng/μl – Sigma, cat. no. I9278 –, β-mercaptoethanol 0.5 mM – Gibco, cat. no. 31350), to induce the formation of neuroepithelial buds and ventricle-like structures. Lastly, from day 17 onward, medium was changed every 3-4 days, and organoids were kept in Cerebral organoid Differentiation medium with Vitamin A (B27 with Vitamin A, Gibco, cat. no. 17504), to allow extensive growth and final differentiation in defined brain regions. All organoids were kept inside an incubator at 37°C, 5% CO2 and 95% humidity.

### Immunofluorescence staining and imaging

For each cell line, 3 hWBOs at 2 months (from the initial seeding of the cells in 96-wells plate), *i.e.,* approximatively the same age as the constructs used for the electrophysiology, were fixed in 4% paraformaldehyde (PFA, Sigma, cat. no. 1004965000) overnight at 4°C. Subsequently, they were washed three times in PBS for 15 min at room temperature (RT). Sectioning was performed embedding the organoids in 3% low-melting agarose (ThermoFisher, cat. no. R0801) and cutting 70 μm-thick sections using a vibratome (Leica VT1000S). Sections were then processed following a protocol adapted from [29]. Briefly, they were permeabilized and blocked with blocking buffer (PBS with Fetal Bovine Serum 5% V/V – Gibco, cat. no. A5256701 –, Bovine Serum Albumin 2% M/V – Carl Roth cat. no. 8076.3 –, Tri-sodium citrate dihydrate (previously diluted in water as indicated in the datasheet) 0.1% V/V – AppliChem, cat. no. A1351 –, Sodium Azide (previously diluted in water as indicated in the datasheet) 0.1% V/V – Carl Roth, cat. no. K305.1) and 0.5% Triton X-100 (Sigma, cat. no. X100) for 90 min on a shaker at RT. After that, sections were incubated for 48 h on a shaker at RT with the following primary antibodies, all diluted in blocking buffer: anti-MAP2 (microtubule-associated protein 2 marking mature neuron dendrites; produced in Chicken, Abcam, cat. no. ab92434; diluted 1:1000); anti-CTIP2 (transcription factor marking deep-layer, layer V–VI cortical neurons; produced in Rat, Abcam, cat. no. ab18465; diluted 1:100); anti-SATB2 (transcription factor marking upper-layer, layer II–IV cortical neurons, produced in Rabbit, Abcam, cat. no. ab34735; diluted 1:100); anti-S100B (calcium-binding protein localised to the cytoplasm of mature astrocytes; produced in Mouse, Sigma, cat. no. S2532; diluted 1:1000); and anti-ChAT (choline acetyltransferase, the rate-limiting enzyme of acetylcholine synthesis, used to identify cholinergic neurons; produced in Rabbit, ThermoFisher, cat. no. PA5-29653; diluted 1:100). Sections were washed three times for 5 min in PBS and then incubated with the secondary antibodies diluted 1:1000 in a solution of 0.05% Tween20 (Sigma, cat. no. P7949) in PBS, together with Hoechst 33342 (Invitrogen, cat. no. 62249, diluted 1:500) for 2 h on a shaker at RT. The following Alexa Fluor secondary antibodies raised in goat were used: anti-rabbit IgG (H+L) Alexa Fluor 647 (Invitrogen, cat. no. A-21244), anti-chicken IgY (H+L) Alexa Fluor 568 (Invitrogen, cat. no. A-11041), anti-mouse IgG (H+L) Alexa Fluor 488 (Invitrogen, cat. no. A-21121) and anti-rat IgG (H+L) Alexa Fluor 488 (Invitrogen, cat. no. A-11006). Mouse and rat primaries were never combined in the same staining. Secondary-only controls, processed in parallel and imaged with the same settings, were used to assess background and set acquisition parameters. After washing three times for 5 min in PBS and one time for 5 min in water, sections were kept in PBS and mounted onto glass slides using Fluoromount-G Mounting Medium (ThermoFisher, cat. no. 00-4958-02).

Images were acquired with 20x air objective using Yokogawa Cell Voyager CV8000 High-Content Screening System, equipped with 405/488/561/640 nm lasers. Pinhole diameter was set to 50 μm. To identify the organoids, a pre-scan of each slide was performed using a 4x air objective based on the HOECHST counterstain signal. Such pre-scan generates a mask enabling the automated imaging of each section. Laser power was in most cases 100%, while exposure time varied from 50 to 140 ms, depending on the laser wavelength, *i.e*., 50 ms for 405 nm channel, 140 ms for 640 nm.

### HD-MEA plating and construct maintenance

Electrophysiological recordings were performed using a Maxwell Biosystems MaxTwo high-density microelectrode array (HD-MEA) platform, equipped with a chamber with controlled temperature (set at 37°C) and CO_2_ (set at 5%), and the software MaxLab Live [30]. Within such system, MaxTwo 24-Well Plates were used, each containing a CMOS-based HD-MEA of 26400 platinum electrodes (17.5 µm center-to-center pitch; sensing area 3.85 × 2.10 mm^2^), of which up to 1020 can be recorded simultaneously. The chips were sterilized in 70% ethanol under an UV lamp for 90 min. Chips were double coated with Poly-D-Lysine (Sigma, cat. no. P7886, 0.1 mg/ml in PBS and left polymerize O/N at 37°C) and Laminin (Sigma, cat. no. L2020, 0.01 mg/ml in PBS and left to polymerize 1 h at 37°C). Each 1-month-old organoid was placed in the middle of one well, one organoid per well, and let partially dry. A drop of Geltrex was applied on the top of each organoid and left to polymerize, anchoring the constructs to the chip surface. Lastly, 750 μl Cerebral Organoid differentiation medium with Vitamin A was slowly dispensed in the wells; thereafter, it was changed every 3-4 days. The MEA chips were kept inside an incubator at 37°C, 5% CO_2_ and 95% humidity. Electrophysiological recordings were performed starting from approximatively 30 days after plating (total 2 months *in vitro*). Since each well hosted a single organoid, throughout the manuscript the number of organoids corresponds to the number of recorded arrays.

### Recording medium and Carbachol administration

Twenty-four hours Baseline (*i.e*., before CCH exposure) recording (see next section), media was switched to 750 μl Brainphys supplemented (Brainphys – Stemcell technologies, cat. no. 05790 – with its own commercial supplement – Stemcell technologies, cat. no. 05711 –, further added with B27 1x, N2 1x, GDNF 20 ng/ml – PeproTech, cat. no. 450-10 –, BDNF 20 ng/ml – PeproTech, cat. no. 450-02 –, C-AMP 500 μg/ml – Biosynth, cat. no. ND07996 –, GlutaMAX 1x, Non-essential aminoacids 1x). The Response (*i.e.,* before CCH exposure) activity was then recorded after direct addition of Carbachol to the same well (see next section). More specifically, carbachol (CCH, Merck, cat. no. C4381) was dissolved in PBS and diluted in supplemented BrainPhys to a 1 mM intermediate solution, which was added to each well to a final concentration of 20 μM.

### Experimental protocol for electrophysiological recording

The day of the recording, the MaxTwo system was initialized, and the electrode offsets were calibrated. Signals were acquired at a sampling rate of 10 kHz with an amplifier gain of 512×. An Activity Scan was then performed using the Checker board configuration available through the MEA software (30 second recording for each configuration, covering the whole array) to map most active electrodes across each well. Spontaneous network activity (*i.e.,* baseline) was subsequently recorded for 300 seconds per well using the Networks assay. The electrodes for this assay were selected from the corresponding Activity Scan with the “Hot spots” method, which prioritizes the electrodes with the highest firing rates and their closest ones, to build the recording configuration (up to 1020 electrodes all over the array), and all the other parameters were left at default settings. Note that, in this context, “spot” refers to the electrode selection performed by the MaxLab Live software, whereas in the rest of the manuscript “spot” denotes the 70-µm circular clusters of electrodes used for LFP analysis. After the baseline recording of 300 s, hWBOs were stimulated using CCH and the Response activity, probing a cholinergically-driven state was recorded with the same Network assay as the baseline. All recordings were performed inside the integrated incubation chamber of the MaxTwo system, and CCH was added directly to the well without removing the plate, so that temperature, humidity and CO₂ remained stable throughout the session. The response recording was started 390 s after CCH administration, to allow the drug to diffuse within the medium and the organoids and mechanical perturbations due to liquid addition to subside (see supplementary S2). Immediately after the Response recording, the medium was switched back to Cerebral Organoid Differentiation Medium with Vitamin A.

For each cell line, 3 different batches of organoids, with 12 hWBOs per batch, were tested. Of the 72 organoids plated, 12 were excluded before analysis because the MaxLab Live software does not record from wells whose well-averaged Mean Firing Rate is below 0.1 Hz, leaving 50 organoids (24 from the WT232 and 26 from the WT15 line).

For characterising the baseline (Figure 1), the 5 minutes Baseline recording of 24 organoids (all from the same batch) were considered, whereas for characterising the response (Figures 2 and 3), the 5 minutes Baseline and 5 minutes Response recordings of all the organoids recorded were considered (n = 50 organoids).

For the repeated CCH exposure experiment (Figure 4), the protocol was repeated for six consecutive weeks on the same constructs, which were followed longitudinally; all the organoids recorded were considered for the analysis (n = 50 organoids). The acute CCH stimulation reported in Figures 2 and 3 corresponds to the week-1 session of the repeated-exposure experiment.

### Electrophysiological signal processing

The electrophysiological data were processed with a custom-made algorithm developed in MATLAB environment, version R2023b [31].

The signal was split into a low-frequency component (below 300 Hz) to isolate the Local Field Potentials (LFPs) and a high-frequency component (above 300 Hz) to isolate the Multi-Unit Activity (MUA), respectively. The LFP was performed by applying a 2nd-order Butterworth band-pass filter [32], with cutoff frequencies at 0.5 Hz and 300 Hz, whereas the MUA was obtained by applying a 10th-order Butterworth high-pass filter with a cut-off frequency 300 Hz [33].

The MUA-filtered signal was analysed to detect spikes and extract spike-related metrics. Spikes were detected with a custom implementation of the Precision Timing Spike Detection (PTSD) algorithm [34, 35]. The detection threshold was set at 8 times the standard deviation of the background noise, estimated for each electrode. A peak lifetime period of 2 ms and a refractory period of 1 ms were used. Spike detection algorithm generates a spike train for each electrode, from which the following metrics of neural dynamics were extracted: Mean Firing Rate (MFR), Inter-Spike-Interval (ISI), Mean Burst rate (MBR), Inter-Burst-Interval (IBI), number of Network Bursts (NB) and Inter-Network-Burst-Interval (INBI). A burst was defined as a sequence of at least 5 spikes with ISIs shorter than 100 ms. A network burst was defined as a sequence of bursts whose onsets were separated by no more than a given inter burst event interval (IBeI) threshold, involving at least 20% of active electrodes. The IBeI threshold was computed for each recording from the IBeI distribution; when no threshold could be identified, a default value of 100 ms was used. Electrodes were considered active if their mean firing rate exceeded 0.1 spikes/s. MUA analyses were adapted from SpyCode [35].

Because *in vivo* the LFPs reflect the synchronized activity of local neuronal populations [19], LFP analyses were computed using the mean signal of spatially-clustered electrodes, hereafter referred to as spots. Such spots were defined as circular regions with a radius of 70 μm and with a maximum of 50 active, nearby electrodes. For each spot, a scalogram was obtained by continuous wavelets transform (Morse Wavelet family with symmetry parameter = 3, and time-bandwidth product *P^2^* = 60). The inverse continuous wavelets transform was then used to reconstruct band-limited time series over the entire recording for the Delta (*δ*, 0.5–4 Hz), Theta (*θ*, 4–8 Hz), Alpha (α, 8–12 Hz), Beta (*β*, 12–30 Hz), and Gamma (γ, 30– 300 Hz) frequency bands, with cut-off frequencies set according to the literature [36]. For each band, the squared magnitude of each reconstructed signal was integrated over time to obtain the band’s integral power (*μ*V^2^ ⋅ *m*s). The instantaneous amplitude and phase of each band were then extracted via the Hilbert transform and used to compute the Modulation Index (MI), which quantifies the phase-amplitude coupling between each pair of frequency bands [20, 33]. In particular, we set the number of phase bins to 18, as recommended in [20], which provides adequate phase resolution while preserving numerical stability. MI values were not normalised against surrogate distributions and are therefore reported as relative measures for comparison across band pairs within the same condition. In addition, multitaper spectrograms were computed over the 0.5–50 Hz range for visualisation of the spectral content, and Delta activity was further characterised from these spectrograms [18]. Multitaper spectrograms were computed using three interdependent parameters: the spectral window size (N), the time half-bandwidth product (TW = N·Δf/2) and the number of tapers (L = ⌊2TW⌋ − 1). The sliding window size was set to N = 80 with a shift of 0.5 s (hence the total number of time bin is set to 441) and, given a spectral resolution of Δf = 1 Hz, the time half-bandwidth product and the number of tapers were derived as TW = N·Δf/2 = 40 and L = 2TW − 1 = 79. For each time bin, spectral power was averaged across Delta frequencies to obtain a time series of Delta power, expressed in decibels (dB) relative to 1 *μ*V^2^. These time series were then averaged over the Baseline and Response periods. Each spot therefore yielded four values: the mean Delta Power (*μ*V^2^ ⋅ ms) and the mean Delta spectral power (dB), before and after CCH treatment.

To assess state transitions in delta activity, the Baseline and Response spectrograms of each spot were concatenated into a single, continuous 600 s Delta band spectrogram (the interval between the two recordings is not considered), as transition could not be resolved within either recording alone. Following [37], a Principal Component Analysis (PCA) was applied to the concatenated spectrogram, and the scores of the first principal component (PC1) were tested for bimodality via Hartigan’s Dip test [38] using the MATLAB implementation by Mechler [39]. In bimodal spots, each time bin was assigned to State 1 or State 2 by applying Otsu thresholding on the bimodal distribution [40]. The classification therefore relied on a two-step criterion: bimodality of PC1 was used only as a pre-screening step, since the junction between the recordings performed before CCH and after CCH exposure may itself introduce a discontinuity; a spot was classified as responding only if, in addition, the state after CCH exposure showed a lower mean Delta power than one before CCH exposure.

### Statistical analysis

Statistical analyses were performed in GraphPad Prism (version 10.6.1) [41], except for the bimodality analysis of PC1 scores, which was carried out in MATLAB R2023b. Data distribution was assessed with the D’Agostino–Pearson, Anderson–Darling, Shapiro–Wilk and Kolmogorov–Smirnov normality tests; all metrics consistently deviated from normality, and non-parametric tests were therefore used throughout. Sample size was defined a priori by power analysis on pilot datasets, which indicated a minimum of 10 organoids per experiment; the number of organoids actually analysed exceeded this threshold in all experiments. Outliers were identified with the ROUT method (Q = 1%) and removed before analysis.

Band-limited Integral Power values across the five frequency bands (Figure 1.e) were compared via the Friedman test, pairing the values obtained from the same organoid, followed by Dunn’s multiple comparison test. Baseline and Response values of each MUA metric (Figure 2.c–h) and of each LFP metric (Figure 3.c–e) were compared via the two-tailed Wilcoxon matched-pairs signed-rank test, pairing the two conditions within each organoid; for the LFP metrics, effect sizes were computed as r = Z/√N and are reported together with the median percentage change. Bimodality of PC1 scores was assessed via Hartigan’s Dip test at α = 0.05.

Significance was defined as *p ≤ 0.05, **p ≤ 0.01, ***p ≤ 0.001 and ****p ≤ 0.0001. Throughout the manuscript, n indicates the number of organoids and is reported in each figure legend.

## Code availability

The code used for all data analysis is protected from copyright (license requested, waiting for the commission approval).

## Acknowledgements

This work was funded by the European Union through the Horizon Europe Programme under the EIC Pathfinder Open project NAP (Grant Agreement No. 101099310).

## CRediT authors contributions

S. Cerchio – investigation, methodology, software, formal analysis, algorithm development and validation, visualization, writing - original draft, writing - review and editing. F. Tozzi – software, formal analysis, writing – review and editing. F. Fontana – software, formal analysis, writing – review and editing. G. G. Giro – investigation, methodology, supervision, writing – review and editing. J. C. Schwamborn –project administration, resources, supervision, validation, writing – review and editing. C. Magliaro – conceptualization, project administration, resources, supervision, data curation, writing – review and editing.

