## Supplementary material (S1, S2, S3) for "Human brain organoids display sleep-like slow-wave activity modulated by cholinergic stimulation"

### S1. Baseline modulation indexes

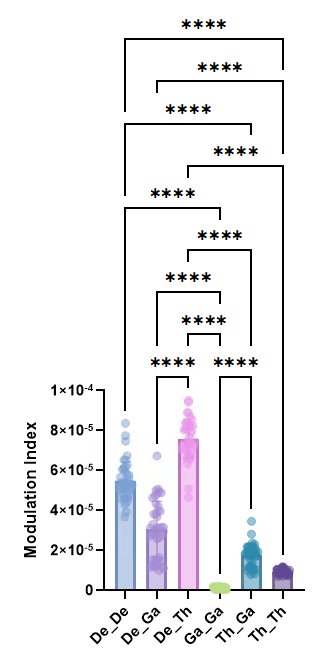

**Figure S1. Modulation indexes of hWBOs at the baseline**

Modulation indexes of the different combinations of waves, quantifying phase-amplitude coupling for each band pair, extracted from the LFP signal. Each dot represents the value of the parameter for an organoid derived from either the WT232 or WT15 cell line (value averaged across all the spots of that organoid). After outlier identification, Friedman test followed by Dunn’s multiple comparison test was performed, on organoids derived from one of the three independent batches per cell line (n = 24 organoids in total), ∗∗∗∗p ≤ 0.0001.

### S2. Experimental pipeline optimization

To establish the optimal recording window after CCH administration, a theoretical approach was conducted initially, by calculating the expected molecular diffusion time through the construct. Assuming a spherical organoid with a radius 𝑟 = 1 mm, an approximated tissue density equivalent to water, and a CCH hydrodynamic radius 𝑟_ℎ_ = 2.5 Å, the diffusion coefficient (𝐷) using the Stokes-Einstein equation [1] was calculated:

$$D=\frac{k_{B}T}{6\pi\mu r_{h}}$$

Where 𝑘_𝐵_ is the Boltzmann constant, 𝑇 is the absolute temperature (310.15 K), and 𝜇 is the dynamic viscosity of the medium. The characteristic diffusion time (𝑡_𝑑_) required to reach the center of the organoid was then estimated using the classic relation:

𝑡_𝑑_=𝑟^2^/𝐷

The theoretical model predicted 𝑡_𝑑_ ~ 16 minutes. To validate this finding, CCH 20 𝜇M was directly administered in the well – 24h after complete switch to Brainphys supplemented media – and the MFR was monitored for 5 minutes before administration, and then over a 30 min (1800 s) recording period after administration. Spontaneous activity was analyzed by pooling and averaging the number of spikes produced across all active electrodes within consecutive 300-second bin intervals (e.g. baseline, 0–300 s, 300–600 s, up to 1800 s). MaxLab software was exploited to determine in a first instance the number of spikes recorded by each electrode: immediately after CCH administration, a “Network assay” was performed, and on this raw data an “Activity analysis” was performed in the MaxLab environment (setting Firing Rate threshold to 0.1 Hz, Spike amplitude threshold to 20 μV and ISI threshold to 100 ms). Statistical analysis was performed counting the number of spikes recorded per each electrode and averaging this number over the entire array, per each time window (Figure S1). Based on these results, a waiting period of 6.5 mins between CCH administration and response recording was adopted for this study.

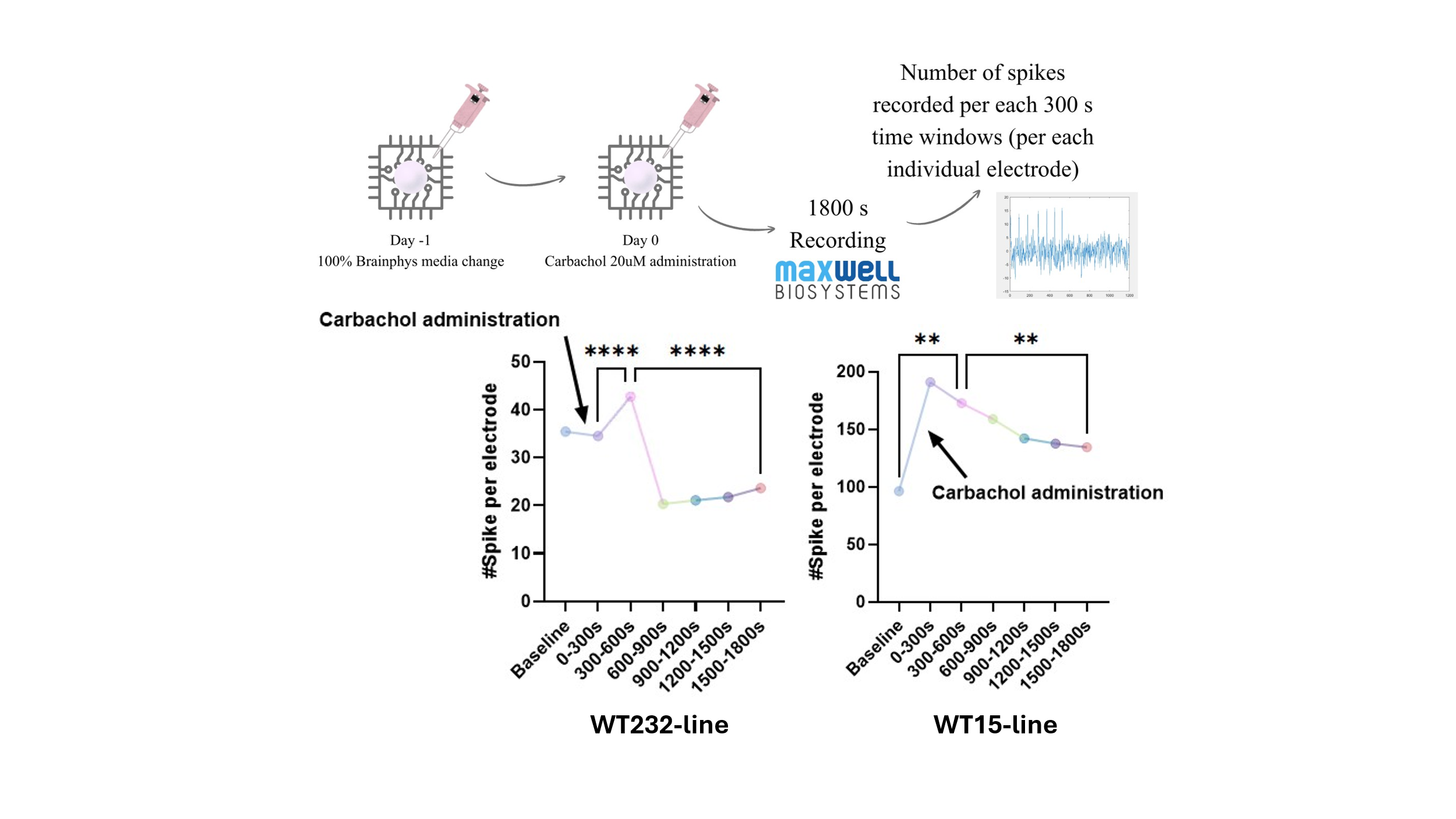

**Figure S2. Pipeline optimization: analysis of the evolution of the constructs activity after CCH administration**

Each point is obtained first summing all the spikes recorded by each electrode within each 300s time window (baseline, and then from 0 to 1800s after CCH administration) and then mediating this number over all the array electrodes. This analysis was qualitatively conducted on two different organoids, generated from WT232 and WT15 cell lines. Statistical analysis was performed using Friedman test with Dunn’s multiple comparison test, setting a pairing between spike counts recorded by the same electrode, ∗∗p ≤ 0.01 and ∗∗∗∗p ≤ 0.0001.

### S3. Inter-line electrophysiological differences

To assess whether the organoid line affected the results, we compared all parameters between the two lines both before and after the CCH administration. Statistical analyses were performed using mixed effect ANOVA on JASP (Version 0.95.4) [2].

In particular, given that the parameters are positive by definition and long-tailed, we decided to use a Gamma distribution with a log-link function. Only the average duration and average NIBI make use of a Gaussian distribution with and identity-link function since they show a quite symmetric distribution (even if positive-definite). For all the parameters, the regression equation used in the model, given the observation *i*, belonging to the organoid *j*, batch *k* and week *l*, is:

$$Y_{i}=\beta_{0}+\beta_{line} {line}_{i}+\beta_{state} {state}_{i}+b_{0,j}^{org}+b_{line,j}^{org} {line}_{i}+b_{state,j}^{org} {state}_{i}+b_{0,k}^{batch}+b_{line,k}^{batch} {line}_{i}+b_{state,k}^{batch} {state}_{i}+b_{0,l}^{week}+b_{line,l}^{week} {line}_{i}+b_{state,l}^{week} {state}_{i}+\varepsilon_{i}$$

Where the fixed effect are the cell line and the experimental state – namely before or after the carbachol (CCH) administration – while, the random effects are the organoid, the batch, and the week. The random effects for each grouping factor are drawn jointly from normal distributions, independently across levels and across factors. In particular, to assess the effect of the cell line we evaluated if the p value associated to this fixed effect shows significance (p < 0.05). Results reveal significance in the cell line effect for the average duration which was discarded from the following analyses.

Moreover, for the final statistical analysis, we decided to concentrate the attention only on the first week, hence neglecting the week random effect. Since it is known the effect of the batch to be negligible [3] we decided to group the distributions only according to the experimental phase – before and after CCH administration – using, so, a Wilcoxon (paired) test for the final analysis shown in the main text.

**Table S3.** Statistical results from the GLMM model assessing the effect of the cell line on the organoids, considering all the other experimental effects (fixed effect of the experimental state – before/after CCH administration –, the random effects of week and batch, and the nested effect of the organoid itself).

The GLMM analysis is performed as described in the SI text. One of the fixed effects is the cell line so as to understand if it has a negligible effect in this design of the experiment. Significance was defined as ∗p ≤ 0.05, ∗∗p ≤ 0.01. MFR: mean firing rate; ISI: inter-spike-interval; MBR: mean burst rate; IBI: inter-burst-interval; NIBI: inter-network-burst-interval; MI: modulation index.

| **Quantity** | **p** | **Significance** |
| --- | --- | --- |
| MFR | 0,169 | ns |
| ISI | 0,185 | ns |
| MBR | 0,934 | ns |
| Average IBI | 0,334 | ns |
| # Network burst | 0,584 | ns |
| Average NIBI | 0,305 | ns |
| Average active electrodes | 0,9 | ns |
| Delta energy (in dB) | 0,401 | ns |
| Alpha integral power | 0,608 | ns |
| Beta integral power | 0,616 | ns |
| Delta integral power | 0,506 | ns |
| Gamma integral power | 0,515 | ns |
| Theta integral power | 0,595 | ns |
| MI_de-de | 0,423 | ns |
| MI_de-ga | 0,457 | ns |
| MI_de-th | 0,148 | ns |
| MI_ga-ga | 1 | ns |
| MI_th_ga | 0,302 | ns |
| MI_th-th | 0,628 | ns |
